# Improved Parameterization of Ion Channel Kinetic Models with Dataset Supplementation

**DOI:** 10.64898/2026.12.03.771169

**Authors:** Max E. Schoening, Jonathan R. Silva

## Abstract

Markov models of ion channel kinetics can represent state-dependent gating behavior that simpler Hodgkin-Huxley formulations cannot, and demand for larger topologies has grown alongside new experimental measurements and models of drug binding. However, parameterizing these large models against sparse voltage-clamp datasets frequently produces overfitting, where models reproduce their training data closely but behave erratically under conditions unseen during training. To address this limitation, we present an optimization pipeline that fits a cubic interpolating spline to each voltage-clamp protocol and samples one supplemental datapoint between each pair of measured points, roughly doubling dataset density without additional experiments. We tested this approach by optimizing 11-state Markov models to two behaviorally distinct datasets, Nav1.5 sodium current (I_Na_) recorded in *Xenopus* oocytes and the fast transient outward potassium current (I_to,f_) recorded in human left ventricular myocytes, comparing the 20 best of 500 optimization runs trained on baseline and interpolation-supplemented versions of each dataset. Interpolation reduced average validation error by about 73% for I_Na_ and 82% for I_to,f_ and largely eliminated the erratic deviations seen between training points in baseline models. Interpolated models also tracked measured conductance traces more consistently, even though neither training set constrained trace shape, suggesting that their lower validation error does not arise solely from validation points informing the interpolating splines. These improvements came at the cost of about 54% to 65% longer optimization runtime. Parameter diversity was similar in both groups, suggesting that interpolation neither resolves the practical unidentifiability of these models nor artificially collapses their solution space. Together, these results indicate that dataset supplementation through interpolation suppresses overfitting in large Markov models trained on sparse data, without requiring any new experimental measurements.

## Introduction

Electrical excitability in neurons^1^, pancreatic β-cells^2^, and cardiac myocytes^3^ emerges from the kinetics of ion channel gating, and discrete-state Markov models have become a widely used means of interrogating that relationship computationally. Their utility stems from an explicit treatment of state dependence, where the transitions available to a channel at any moment are determined by the conformation it currently occupies. Specifically, each functional conformation is assigned its own state, and states are connected through transition rates that are typically voltage-dependent, allowing these models to capture coupled gating behaviors that Hodgkin-Huxley-style formulations, which assume independent channel gates, cannot reproduce^4^. This improved behavioral fidelity at the ion channel level has already enabled the creation of computational cardiomyocyte models that are both more representative of their underlying biology and more realistically responsive to arrhythmia-revealing perturbations such as changes in pacing rate^5^, beta-adrenergic stimulation^6^, and disease-linked channel mutations^7^.

As these state-dependent models have become more widespread, demand has sharply risen for models of greater complexity^4^, both in terms of the number of discrete states represented and the number of parameterizable transition rates between them. The development of experimental techniques that optically track voltage-sensor conformational changes, such as voltage-clamp fluorometry, has produced domain-specific gating measurements that can only be captured by Markov topologies with sufficient discrete states^8^. Furthermore, a global push towards understanding drug-induced arrhythmias has necessitated models of channel-specific drug binding^9,10^, an addition that typically multiplies the number of unique states and potential transitions to represent the altered behavior of drug-bound channels that continue to gate^11,12^.

Despite increased demand for more capable models, efforts to parameterize these relatively large Markov topologies have repeatedly encountered the phenomenon of overfitting, where models trained on insufficient data tend to perform poorly or erratically when simulating conditions unseen during training. When screening all potential Markov topologies for cardiac Na^+^ and K^+^ currents, Mangold et al.^13^ found that adding states beyond the complexity level that each dataset could support caused an increased proportion of optimization runs to stop early due to observed overfitting. In another direct example of this issue, Whittaker et al.^14^ demonstrated that if a Markov model is fit to a single, simple voltage pulse and then used to simulate a much more complex pulse protocol, the under-constrained model produces severely incorrect and often volatile behavior.

To address this limitation of overfitting due to dataset sparsity, we present a new Markov model optimization pipeline that uses cubic spline interpolation to generate realistic supplemental datapoints for model training. By roughly doubling per-protocol dataset size with points derived from and matching measured biological trends, we aim to reduce overfitting in poorly constrained Markov models without requiring any additional experimental data.

## Methods

### Selection of Suitable Markov Model Structures

Prior work from our group^13^ investigated the optimization behavior of Markov models as the complexity of their underlying topology increases. While primarily aimed at identifying optimal topological features for Markov models of Na^+^ and K^+^ channels, this study also noted a clear pattern of overfitting past a dataset-dependent topology complexity level. Specifically, as additional states and edges were added to model structures that already accurately captured their underlying datasets, a larger proportion of optimization runs had to be terminated early due to observed overfitting behavior. For these topologies, early stopping not only artificially limits training time and final accuracy, but also finalizes parameter sets that are already overfit.

To target exactly these scenarios where relatively large Markov models are most prone to overfitting, we chose to test our method on 11-state model graphs. We found that this complexity level consistently produced overfitting on our test datasets (shown in baseline results in Figures 2C–E and 3C–E) while remaining within the range of model sizes that have been necessary in previously published modeling projects^12,15^. To select our topologies, we followed established methods from Mangold et al.^13^ and produced a list of all unique, connected, 11-node graphs with a maximum node degree of four using *nauty*, a C-based program for both generating sets of graphs and identifying non-isomorphic representatives^16^. Then, we filtered these graphs for biophysical relevance in Python using the NetworkX library^17^, removing any graph containing a cycle longer than four states and producing a list of all 11-state graphs suitable for Markov models of ion channel kinetics. Finally, this list was randomly sampled to select two model structures, one for each experimental dataset, to use for our test cases (Figures 2A and 3A).

### Initialization of Model State Probabilities

Before simulating any voltage-clamp protocol, we define initial state probability values from which subsequent timesteps evolve. Following established protocols on Markov model formulation, we calculate these initial state probabilities for each model given a holding voltage V_m_ by setting the vector of per-step probability changes to zero and imposing the known constraint on the system of model ODEs that all state probabilities must sum to exactly one^18^. Together, these conditions enable solving for the steady-state probabilities directly. A more detailed explanation of this initialization alongside example equations is available in our previously published tutorial chapter on Markov models of ion channel dynamics^19^.

### Training Set of Voltage-Clamp Protocols

#### *Xenopus* Oocyte I_Na_ Dataset

Voltage-gated Na^+^ channels carry the large, rapidly activating inward current that initiates the action potential upstroke in cardiac myocytes and neurons^20^. In cardiomyocytes, I_Na_ is carried primarily by Nav1.5 channels, which activate and then inactivate within only a few milliseconds of depolarization, making the action potential upstroke and conduction velocity highly sensitive to these fast gating transitions^21,22^. This rapid and strongly voltage-dependent gating has made I_Na_ a frequent target of Markov modeling^23^, providing a well-characterized first test case for our method.

#### Experimental Data Collection

The I_Na_ dataset was previously published by Wagner et al.^24^ and is reused here without new recordings. Voltage-clamp recordings were obtained from 20 *Xenopus* oocytes heterologously expressing human Nav1.5 (Q14524-1 R1027Q) and Navβ1 at 18–19°C, with temperature maintained by an HCC-100A temperature controller (Dagan Corporation). mRNA was diluted to ∼1 µg/µl, and each oocyte was injected with 50–56 ng at a 3:1 ratio of Nav1.5 α to Navβ1 subunits, then incubated at 18°C for 1–2 days in ND93 solution (in mM): 93 NaCl, 5 KCl, 1.8 CaCl₂, 1 MgCl₂, 5 HEPES, 2.5 Na-pyruvate, plus 1% penicillin-streptomycin, pH 7.4. Cut-open vaseline-gap (COVG) recordings were performed with a CA-1B cut-open amplifier (Dagan Corporation) interfaced to a computer via a Digidata 1440A A/D converter (Molecular Devices) using the Clampex software package (v10, Molecular Devices). The internal (current-injection chamber) recording solution contained (in mM): 105 NMDG, 10 Na-MES, 20 HEPES, and 2 EGTA, pH 7.4. The external (guard and recording chamber) recording solution contained (in mM): 25 NMDG, 90 Na-MES, 20 HEPES, and 2 Ca-MES₂, pH 7.4. For additional detail, see Wagner et al.^24^ The voltage-clamp protocols applied to this dataset are described below and illustrated in Figure 2F alongside representative recorded and simulated currents.

#### Initial Conditions

Before simulation, steady-state probabilities were computed at −100 mV.

#### Voltage-Conductance (G-V)

A pulse between −120 and +20 mV is applied and held for 10 ms. Peak amplitude of conductance is recorded for each pulse. Simulated values are normalized to the maximum after collection.

#### Steady State Inactivation

A conditioning pulse between −150 and +20 mV is applied and held for 500 ms to drive channels into their inactivated states. Then, a test pulse at −20 mV is applied and held for 25 ms, and the peak amplitude of conductance during this final test pulse is recorded. Simulated values are normalized to the maximum after collection.

#### Recovery from Inactivation

A depolarizing pulse at −20 mV is applied and held for 200 ms to drive channels into their inactivated states. Then, a test pulse at −100 mV is applied and held for between 2 and 1000 ms. Finally, another depolarizing pulse at −20 mV is applied, and the peak amplitude of conductance during this pulse is recorded. Simulated values are normalized to the maximum after collection.

#### Time to 50% Inactivation

A depolarizing pulse between −30 and +20 mV is applied and held for 10 ms. During this pulse, time in ms to 50% decay from normalized peak conductance is recorded. If simulated inactivation is too slow and 50% decay is never reached, the time needed to reach target decay is estimated from the current magnitude of decay from peak. Assuming that beyond its peak, conductance decreases following the general form of exponential decay, we first write the equation defining our measured normalized conductance *g*(*t_meas_*) given the last measurement time *t_meas_*, measured from the time of peak conductance, and an unknown time constant value *τ*:

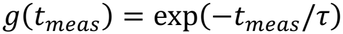

As well as the equation defining the decay to 50% conductance at some future time *t_est_*:

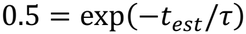

Because *τ* takes the same value in each equation, both may be rearranged to solve for *τ* and set as equal:

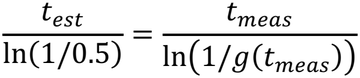

Which can then be solved for the estimated future time at 50% inactivation, *t_est_*:

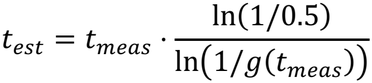

This estimate then replaces the original measurement for error calculation.

#### Time to Peak Conductance

To prevent instantaneous activation, time to peak channel activation is constrained. Specifically, a depolarizing pulse at −10 mV is applied, and the squared difference between one and the simulated conductance at 1.0 ms, normalized to its own peak, is added to model error. This term reaches zero only when simulated conductance peaks at 1.0 ms. In contrast to our other protocols, the specific value of 1.0 ms for this constraint was not experimentally determined and was instead chosen to approximate the millisecond-scale time to peak reported for cardiac I_Na_ at similar temperatures^25^.

### Human Left Ventricular Ito,f Dataset

In contrast to I_Na_, the fast component of the transient outward K^+^ current (I_to,f_) activates rapidly upon depolarization but inactivates over tens of milliseconds, shaping early repolarization and the characteristic phase 1 notch of the ventricular action potential^26^. I_to,f_ is larger in epicardial than endocardial myocytes, and this transmural gradient contributes to arrhythmogenic substrates such as Brugada syndrome^27,28^. Outside the heart, kinetically similar A-type K^+^ currents carried by the same Kv4 channel family regulate action potential timing and repetitive firing in neurons^29^. We therefore chose I_to,f_ as a deliberately contrasting second test case, differing from I_Na_ in inactivation timescale and physiological role.

#### Experimental Data Collection

The I_to,f_ dataset was previously published by Johnson et al.^27^ and is reused here without new recordings. Voltage-clamp recordings were obtained from 20 isolated human LV epicardial (LV Epi) myocytes at 35–37°C within 48 hr of isolation. Experiments were performed using an Axopatch 1D (Molecular Devices) or a Dagan 3900A (Dagan Corp) patch clamp amplifier interfaced to a Dell microcomputer with a Digidata1332 analog/digital interface and the pCLAMP10 software package (Molecular Devices). For recording whole-cell K⁺ currents, pipettes contained (in mM): 135 KCl, 10 EGTA, 10 HEPES, 5 glucose, and 5 K₂ATP, pH 7.2, 300–310 mOsm. The bath solution contained (in mM): 136 NaCl, 4 KCl, 2 MgCl₂, 1 CaCl₂, 0.2 CdCl₂, 0.02 tetrodotoxin (TTX), 10 HEPES, and 10 glucose, pH 7.4, 300 mOsm. For additional detail, see Johnson et al.^27^ The voltage-clamp protocols applied to this dataset are described below and illustrated in Figure 3F alongside representative recorded and simulated currents.

#### Initial Conditions

Before simulation, steady-state probabilities were found at −70 mV.

#### Voltage-Conductance (G-V)

A pulse between −60 and +60 mV is applied and held for 50 ms. Peak amplitude of conductance is recorded for each depolarizing pulse. Simulated values are normalized to the maximum after collection.

#### Steady State Inactivation

A conditioning pulse between −120 and +40 mV is applied and held for 200 ms to drive channels into their inactivated states. Then, a test pulse at +40 mV is applied and held for 50 ms, and the peak amplitude of conductance during this final test pulse is recorded. Simulated values are normalized to the maximum after collection.

#### Recovery from Inactivation

A depolarizing pulse at +40 mV is applied and held for 500 ms to drive channels into their inactivated states. Then, a test pulse at −70 mV is applied and held for intervals ranging between 2 and 6000 ms. Finally, another depolarizing pulse at +40 mV is applied and the peak amplitude of conductance during this pulse is recorded. Simulated values are normalized to the maximum after collection.

#### Time to 10% Inactivation

A depolarizing pulse between +20 and +60 mV is applied and held for 50 ms. During this pulse, time in ms to 10% decay from normalized peak conductance is recorded. If simulated inactivation is too slow and this level is never reached, the required time is estimated as described for the I_Na_ dataset, substituting 0.9 for 0.5 as the target fraction of peak conductance.

#### Time to Peak Conductance

To prevent instantaneous activation, time to peak channel activation is constrained. Specifically, a depolarizing pulse at +40 mV is applied, and the squared difference between one and the simulated conductance at the experimentally measured time to peak of 2.4 ms, normalized to its own peak, is added to model error. This term reaches zero only when simulated conductance peaks at 2.4 ms.

### Cubic Spline Interpolation of Training Datasets

Voltage-clamp protocols produce curves of qualitatively different shapes, ranging from sigmoidal for G-V and SSI to approximately exponential for the inactivation timing protocols and Recovery from Inactivation. Supplementing these datasets therefore requires a generalizable interpolation method that does not presuppose a specific functional form. This requirement rules out interpolation with standard curve equations used to describe patch-clamp datasets, such as the Boltzmann sigmoid, exponential decay, and exponential association curves. Besides these equations enforcing their strict underlying functional shapes, prior work has also shown them to be imperfect approximations of true ion channel activity that are known to yield worse solutions when used for model fitting^30^. Basic polynomial interpolation imposes no such exact shape constraint, but forcing a single polynomial to fit many original points produces high-degree polynomials that oscillate severely near the edges of the dataset range unless dataset size is very small^31^.

Cubic spline interpolation, however, satisfies both of our constraints of generalizability and stability. Not only does interpolation with cubic splines avoid imposing any pre-defined functional form, but it also constructs the final interpolating function from a separate cubic polynomial between each pair of adjacent original datapoints, preventing the oscillations seen under basic polynomial interpolation. Furthermore, cubic spline interpolation guarantees that the first and second derivatives are continuous at each point in the original input dataset, ensuring our final interpolating function transitions smoothly between datapoints^32^. As cubic spline interpolation is already widely used across computer-aided design, animation, and data analysis tasks, we used the well-established SciPy library^33^ for scientific computing in Python to compute the interpolating splines themselves.

Ultimately, direct interpolation using cubic splines fit almost all training protocols smoothly across both of our test cases, with the sole exception being the Recovery from Inactivation curves. Because sampling frequency in typical patch-clamp recovery datasets decreases at higher time values, the resulting non-uniform datapoint spacing produced minor oscillations in interpolating splines. To address this instability, x-values from both recovery datasets were log-scaled prior to spline fitting, effectively normalizing datapoint spacing intervals and producing smooth recovery splines.

### Dataset Supplementation from Splines

Once interpolating splines are computed for each training protocol, they can be sampled at any desired interval to artificially supplement the original training dataset. As we aimed to reduce overfitting by providing additional training support between pre-existing datapoints, we chose to sample one interpolated point in between each pre-existing pair of training points. This means that for any input dataset of size *n*, our method adds *n* − 1 additional points, resulting in a total augmented dataset size of 2*n* − 1.

While our approach only samples between existing points, the interpolating cubic spline does enable extrapolation of values outside of the range of the original training dataset. However, the shape of these extrapolating regions often diverges from the interpolated trend, so our method considers these regions invalid and ignores them during sampling.

### Complete Training Dataset Supplementation Algorithm

For each training protocol, given a dataset *D* containing *n* entries of the form (*x*, *y*) sorted by *x*, and an empty set *D_interp_*:

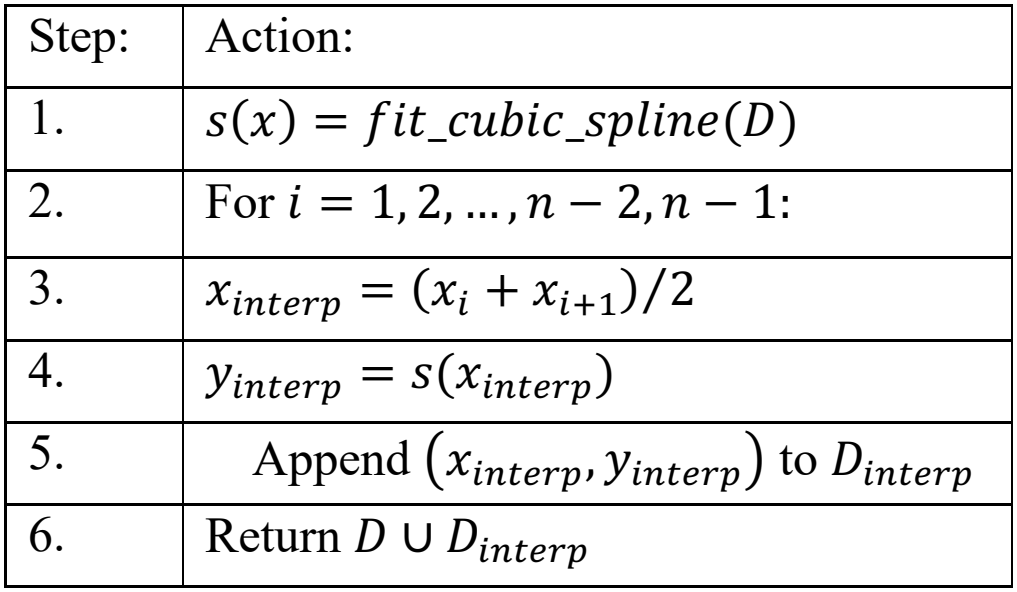

| Step: | Action: |
|---|---|
| 1. | *s*(*x*) = *fit_cubic_spline*(*D*) |
| 2. | For *i* = 1, 2, … , *n* − 2, *n* − 1: |
| 3. | *x<sub>interp</sub>* = (*x<sub>i</sub>* + *x*<sub>*i*+1</sub>)/2 |
| 4. | *y<sub>interp</sub>* = *s*(*x<sub>interp</sub>*) |
| 5. | Append (*x<sub>interp</sub>*, *y<sub>interp</sub>*) to *D<sub>interp</sub>* |
| 6. | Return *D* ∪ *D<sub>interp</sub>* |

Additionally, the first two steps of our pipeline flowchart in Figure 1 offer a visual example of this interpolation-supplementation process.

**Figure 1:**
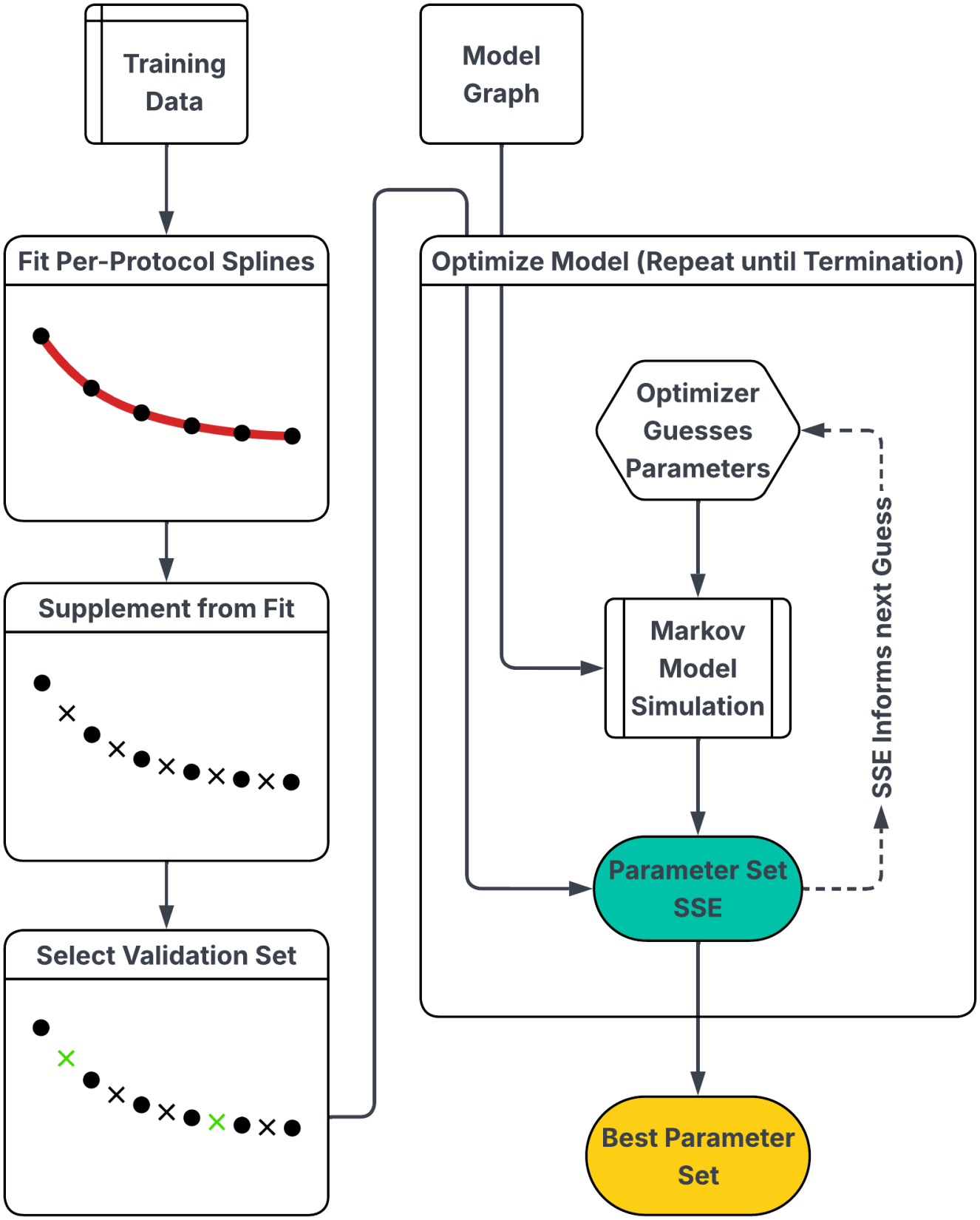
Flowchart of our dataset interpolation method. Given an experimental training dataset and a Markov model graph to train it to, our methodology fits per-protocol cubic interpolating splines, generates supplemental datapoints from fitted splines, then selects validation datapoints from the combined set of experimental and supplemented datapoints. This new interpolation-supplemented dataset is then used in model optimization, where all downstream training steps remain unchanged from established methods.

### Parameter Optimization

As described previously in Mangold et al.^13^ and Teed and Silva^34^, model transition rates take the form:

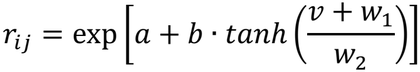

Where *r_i_*_j_ is the transition rate of channels from state *i* to state *j*, *a* and *b* are kinetic parameters specific to each transition rate, *v* is membrane voltage in mV, and *w*_1_ and *w*_2_ are voltage parameters shared between all transition rates. Because both topologies contain closed loops, we enforced microscopic reversibility using the parameterization of Menon et al.^35^, as implemented in Mangold et al.^13^ and Teed and Silva.^34^ Specifically, rather than optimizing *a* and *b* for each transition rate directly, we assigned an independent pair of kinetic parameters to each of the 11 states and 12 edges in a topology and derived the *a* and *b* of each forward and reverse rate from these values, so that the product of rates around every loop is equal in both directions. Each model therefore has 46 optimized kinetic parameters and 48 free parameters in total, including *w*_1_ and *w*_2_.

All parameters were optimized simultaneously using the CMA-ES algorithm^36^ in Python, with a fixed population size of 50 and a maximum number of 1,000,000 objective function evaluations. Optimized kinetic parameter values were bounded between [−10, 10] and voltage parameter values were bounded between [−80, 60] to provide moderate limits to the parameter space. As in Mangold et al.^13^, we optimized both voltage parameters alongside the kinetic parameters. The error to be minimized during optimization was the weighted sum of squared errors (SSE) between experimental and simulated datapoints across all training protocols. Conductance-based protocols were compared on their normalized scale and inactivation timing protocols in ms, with no further normalization by experimental value, tolerance for error within each datapoint’s standard deviation, or stiffness penalty. All I_Na_ protocols were weighted equally, while the I_to,f_ steady state inactivation and recovery protocols were weighted by factors of 2 and 3, respectively, during training. To reduce optimization dependence on starting conditions, 500 independent runs of optimization were performed for each group. Each run returns a single parameter set, and we refer to a topology paired with one such parameter set as a model. Each of these runs begins its search at a different initial parameter set sampled from the scaled quasi-random Sobol sequence^37^, ensuring several unique regions of the search space are explored. As seen in past applications of CMA-ES to Markov model optimization^30^, a large fraction of runs converged to poor local minima, so we chose the 20 parameter sets with the lowest training error from each group for our final comparison.

### Comparison of Experimental Groups

While optimization targeted SSE of a given model for minimization during training, increasing the number of datapoints directly increases the value of the SSE itself and prevents direct comparison between methods. Therefore, after fitting, SSE error values were converted to root mean squared error (RMSE) values for each group based on respective dataset size and used for visualization and analysis of results. Training RMSE therefore includes the weighted protocol terms and the time to peak term, which has no validation counterpart. Statistical significance between the two groups was evaluated independently for both training and validation errors using the Mann-Whitney U test, with p < 0.05 considered significant, and effect size was quantified as the rank-biserial correlation computed directly from each U statistic^38^.

### Model Validation and Overfitting Assessment

For each input training dataset, we randomly selected and withheld 20% of datapoints during optimization for use as a validation set, as is common in computational model training pipelines^39^. When our interpolation method was applied, we selected this validation set after dataset supplementation, ensuring that the added datapoints could be used for validation and the size of the validation set was always the same proportion of the total dataset size. For additional clarity, Figure 1 exemplifies how training data is first collected, then interpolated, and finally split through our validation selection step prior to optimization.

After training, we computed the RMSE of each identified parameterization against both training and validation sets independently for analysis. These metrics provide two measures of model quality essential to our final comparison: training RMSE describes how well each candidate model recapitulates the dataset it was trained on, while validation RMSE describes how accurately each model simulates datapoints it has never seen before. While validation RMSE may stay artificially high if training RMSE is also high and the underlying model has a poor fit, our optimization pipeline consistently identifies models with low training error (see Figures 2B and 3B). Therefore, in our test cases, validation RMSE serves as our primary measure of overfitting behavior, where higher validation error indicates poorer model performance on unseen data and lower error indicates better performance.

**Figure 2:**
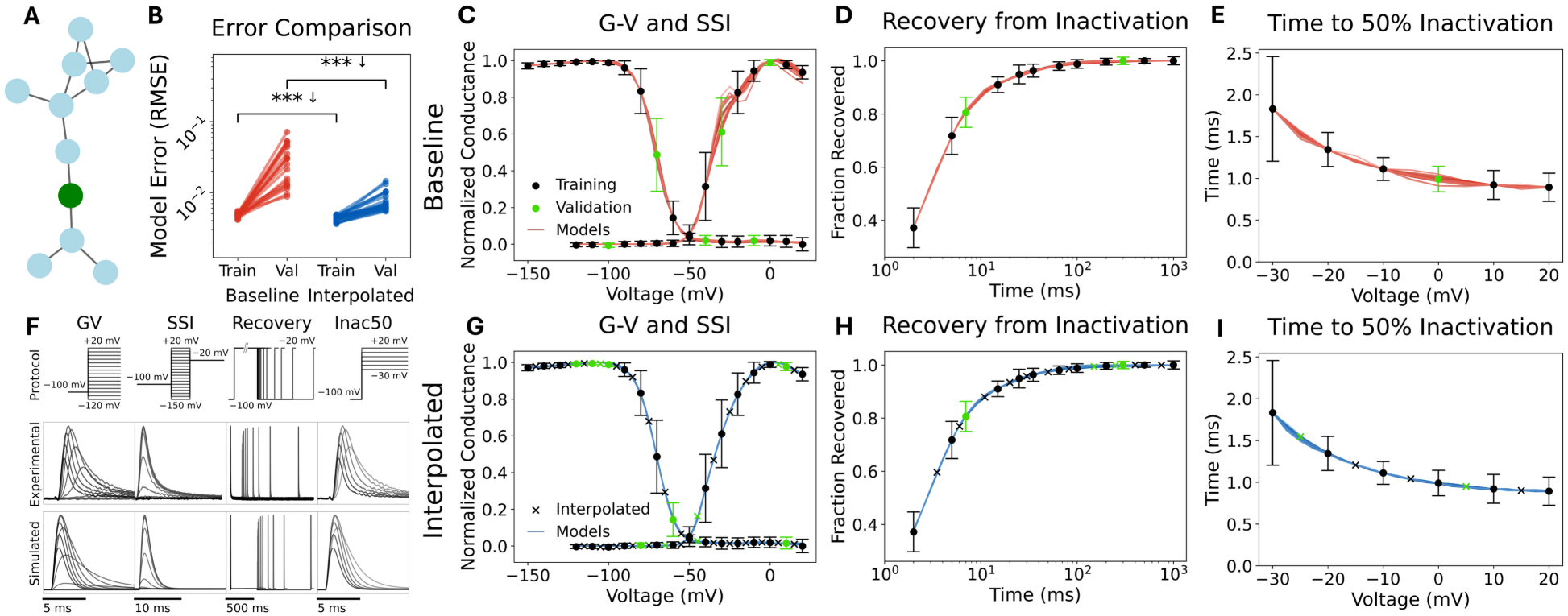
Results of applying interpolation and supplementation to the *Xenopus* I_Na_ dataset. A. Structure of the chosen model topology with open state labeled in green. B. Comparison of training and validation errors for both baseline and interpolation-supplemented datasets. Both error measures are significantly reduced (p<0.001) when models are trained on the interpolation-supplemented dataset. C, D, E. Results of training models on the baseline dataset: Baseline experimental datapoints with SD overlaid above fitted models for voltage-dependent activation (G-V), steady-state inactivation (SSI), recovery from inactivation, and time to 50% inactivation. Qualitative evidence of overfitting is apparent at validation points and simulated midpoints in the G-V, SSI, and time to 50% inactivation protocols. F. Representative conductance traces from experimentally recorded and simulated currents (lowest-training-error interpolated model) below their voltage pulse protocols. G, H, I. Results of training models on the interpolation-supplemented dataset: Baseline and interpolated datapoints with SD overlaid above fitted models for voltage-dependent activation (G-V), steady-state inactivation (SSI), recovery from inactivation, and time to 50% inactivation. Unlike results from baseline, qualitative evidence of overfitting is limited to minor deviations in the time to 50% inactivation protocol.

**Figure 3:**
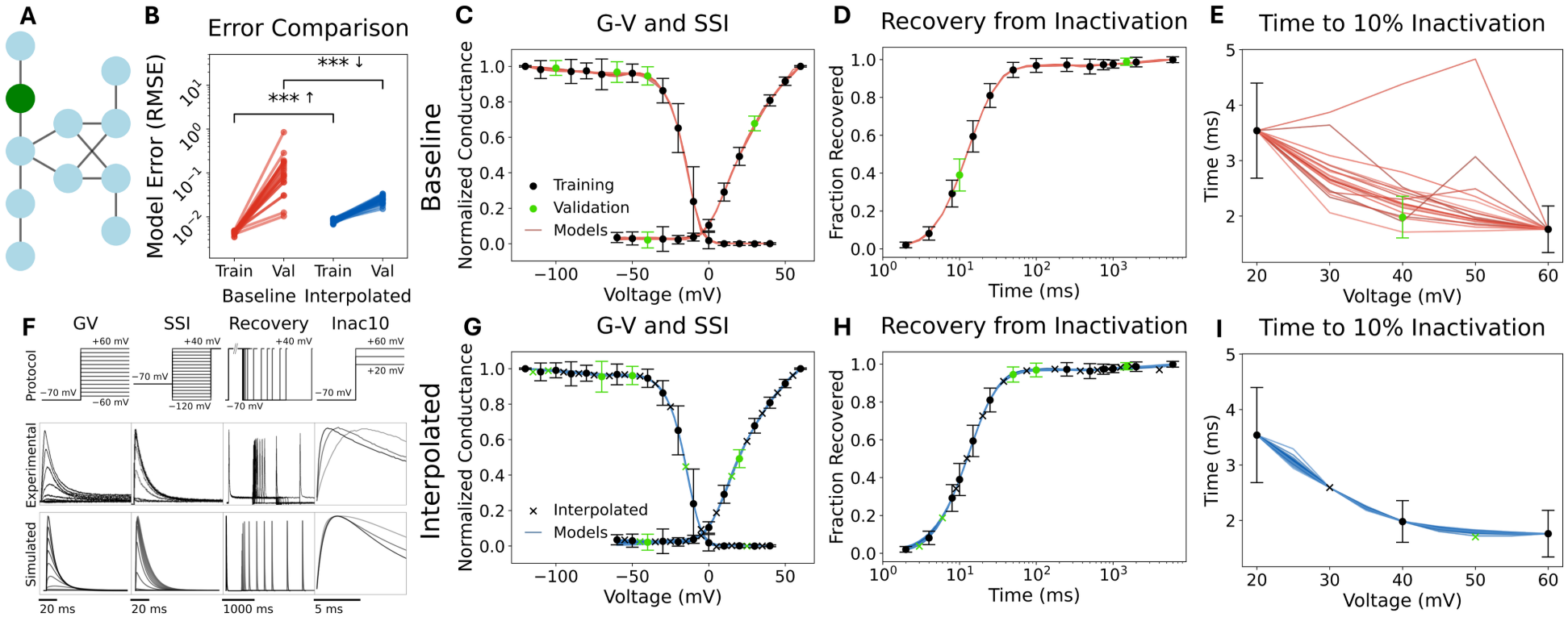
Results of applying interpolation and supplementation to the Human I_to,f_ dataset. A. Structure of the chosen model topology with open state labeled in green. B. Comparison of training and validation errors for both baseline and interpolation-supplemented datasets. Training error is significantly increased (p<0.001) but validation error is significantly reduced (p<0.001) when models are trained on the interpolation-supplemented dataset. C, D, E. Results of training models on the baseline dataset: Baseline experimental datapoints with SD above fitted models for voltage-dependent activation (G-V), steady-state inactivation (SSI), recovery from inactivation, and time to 10% inactivation. Qualitative evidence of overfitting is most apparent in the time to 10% inactivation protocol, where only the +20 and +60 mV measurements constrained training. F. Representative conductance traces from experimentally recorded and simulated currents (lowest-training-error interpolated model) below their voltage pulse protocols. G, H, I. Results of training models on the interpolation-supplemented dataset: Baseline and interpolated datapoints with SD above fitted models for voltage-dependent activation (G-V), steady-state inactivation (SSI), recovery from inactivation, and time to 10% inactivation. Unlike results from baseline, qualitative evidence of overfitting is limited to minor deviations in the time to 10% inactivation protocol.

Because the interpolating spline is fit to the entirety of the input dataset prior to validation set selection, our method notably introduces the issue of data leakage, where information from held-out validation points affects the positioning of the interpolation and therefore provides an optimizer with some knowledge of how to fit those excluded datapoints^40^. Such leakage likely artificially lowers the validation error of models trained on our interpolated datasets. However, we hypothesize that this tradeoff may be necessary when an individual protocol’s dataset is too sparse to support an underlying model’s complexity level. To account for this contamination, we performed two additional forms of model validation that do not rely on validation RMSE.

First, to supply additional “unseen” points to our evaluation pipeline, we simulated each of the top 20 parameter sets at the midpoint between every pair of adjacent x-values in its group’s combined training and validation dataset. For baseline groups these midpoints were computed from the original n datapoints, and for interpolated groups they were computed from all 2n − 1 supplemented datapoints, ensuring that every midpoint fell between, rather than on, the datapoints in each group. Because overfitting primarily appears as poor or erratic model behavior under conditions unseen during training, withheld validation datapoints can only reveal it at the specific x-values they sample, and midpoint simulations extend this check to every interval in between. In contrast to the withheld datapoints, these midpoints have no corresponding experimental measurements, so they cannot be scored with RMSE and instead serve only as a visual assessment of overfitting in Figures 2 and 3.

Second, we compared simulated conductance time courses from the same top 20 parameter sets against measured conductance traces from each experimental dataset. Specifically, I_Na_ traces were simulated at −20, 0, and +20 mV from a holding potential of −100 mV, and I_to,f_ traces were simulated at +20, +40, and +60 mV from a holding potential of −70 mV, with each simulated trace and each measured trace (averaged across 20 cells in each dataset) normalized to its own peak and compared over the first 10 ms of the voltage step. Although our training protocols constrain summary features of each current, such as peak conductance and select activation or inactivation times, none directly constrain the shape of its conductance time course, allowing these traces to serve as a tertiary validation target. Additionally, because our interpolating splines are fit only to these summary features, supplemental datapoints add new values to those protocols but no additional information about trace shape. Models from the interpolated group therefore gain no leakage-driven advantage in this conductance trace comparison.

### Code and Computing Resources

Simulation code was written in C++ and adapted from prior Markov modeling work by our group^13^. Optimization code was written in Python, coupled natively with the “ctypes” module to C++ simulation code, and containerized with Docker to run on the Washington University McKelvey School of Engineering research compute cluster. All code for topology selection, dataset interpolation, optimization, and model simulation is available publicly on GitHub (https://github.com/silvalab/markov_dataset_interpolation).

## Results

While interpolating training datasets to generate additional datapoints adds no new information about underlying channel behavior, our strategy aims to ensure more of the existing information gets encoded into the model during optimization. Specifically, each additional training datapoint contributes its own independent error to the overall training SSE, driving the final identified parameter set towards a model that fits those additional points. Since these points are generated to closely approximate the trends of experimentally measured ion channel physiology in each protocol, constraining our models with these supplemental points should produce models that better recapitulate the entire range of those underlying trends. To test this effect, we optimized models to baseline and interpolation-supplemented versions of both experimental datasets, holding topology, parameter bounds, optimization algorithm, optimization budget, and selection of top models the same between groups to ensure training dataset density remained our only variable. Ultimately, if validation RMSE is significantly lower, points unseen during training are qualitatively closer to their underlying trend, and conductance traces remain physiologically realistic in the interpolated groups, we can infer that our dataset supplementation method encodes more existing information into our identified parameter sets and inhibits overfitting behavior.

### Reduced Overfitting to the I_Na_ Dataset

Interpolating and adding supplemental training data to the I_Na_ experimental dataset greatly reduced overfitting. Models trained on the baseline non-interpolated dataset demonstrated typical overfitting behavior, with deviations from the underlying trend most visible at unseen experimental datapoints and simulated midpoints in the G-V and SSI protocols in Figure 2C and the time to 50% inactivation protocol in Figure 2E. In contrast, baseline models closely followed the recovery from inactivation protocol in Figure 2D. Models trained on the interpolated dataset lacked the sharp deviations seen in Figures 2C and 2E, as shown in their interpolated counterparts in Figures 2G–I, indicating qualitatively that enriching the training dataset through interpolation substantially reduced overfitting. This improvement was supported quantitatively in Figure 2B, where the average validation RMSE of the top 20 models trained on the interpolated dataset was 7.79 × 10^−3^(*SD* 2.59 × 10^−3^), or about 73% lower than that of the non-interpolated group at 2.94 × 10^−2^ (*SD* 1.82 × 10^−2^). This difference was determined to be statistically significant with the Mann-Whitney U test (*n* = 20 per group, *U* = 380, *p* = 3.94 × 10^−8^, rank-biserial *r* = 0.90), indicating that models trained with additional interpolation-supplemented datapoints more accurately simulate conditions unseen during training.

This improved fit extended to the training data in Figure 2B as well, where parameter sets identified using the interpolated dataset had an average training RMSE of 4.27 × 10^−3^ (*SD* 4.18 × 10^−4^), about 11% lower than the baseline group’s error of 4.79 × 10^−3^ (*SD* 3.52 × 10^−4^). This difference was also determined to be statistically significant with the Mann-Whitney U test (*U* = 329, *p* = 2.92 × 10^−4^, *r* = 0.65), indicating that, while the effect is not as substantial as the improvement in validation accuracy, models trained on the interpolation-supplemented dataset fit their training data more closely than their counterparts trained on experimental data alone. Because the interpolated group’s training set contains both experimental and spline-derived points, training RMSE is not computed over identical datapoints between groups, and we cannot attribute this modest improvement to any specific mechanism. Regardless, the absence of any increase in training error alongside a substantially reduced validation error indicates that interpolation suppresses overfitting to the I_Na_ dataset without sacrificing fit to the training data.

### Reduced Overfitting to the I_to,f_ Dataset

When applied to the I_to,f_ experimental dataset, interpolating and adding supplemental training data also greatly reduced overfitting. As seen in the I_Na_ dataset, models trained on the baseline non-interpolated I_to,f_ dataset demonstrated clear overfitting, which was most severe in the time to 10% inactivation protocol in Figure 3E. Specifically, the random selection of validation datapoints withheld the central +40 mV measurement from this three-point protocol, leaving only its +20 and +60 mV endpoints to constrain training, and baseline models diverged widely between them, with one exceeding 4.5 ms at +50 mV. As this was the most sparsely sampled protocol in either dataset, its severity relative to the more densely sampled G-V, SSI, and recovery protocols in Figures 3C and 3D suggests that overfitting worsens as the training data constraining a protocol becomes sparser. Models trained on the interpolated I_to,f_ dataset instead exhibited no visual evidence of these deviations, as shown in Figures 3G–I, the interpolated counterparts of Figures 3C–E, further supporting our observations that enriching the training dataset through interpolation substantially reduces model overfitting. This attenuation of overfitting was reflected quantitatively in Figure 3B, where the average validation RMSE of the top 20 parameter sets from the interpolated group was 2.51 × 10^−2^ (*SD* 4.99 × 10^−3^), about 82% lower than that of the non-interpolated group at 1.43 × 10^−1^ (*SD* 1.80 × 10^−1^). This difference was determined to be statistically significant with the Mann-Whitney U test (*n* = 20 per group, *U* = 354, *p* = 8.18 × 10^−6^, rank-biserial *r* = 0.77), indicating that, on average, models trained on the interpolation-supplemented I_to,f_ dataset simulate unseen datapoints much more accurately than their baseline counterparts.

In contrast to our results from the I_Na_ dataset, parameter sets from the interpolated I_to,f_ dataset in Figure 3B had about an 85% higher average training RMSE of 8.21 × 10^−3^ (*SD* 8.43 × 10^−4^) than that of the baseline group at 4.43 × 10^−3^ (*SD* 4.06 × 10^−4^). This difference was also determined to be statistically significant with the Mann-Whitney U test (*U* = 0, *p* = 1.45 × 10^−11^, *r* = −1.00), indicating an average reduction in model training accuracy. Despite this conflicting trend, this decrease in a model’s precision in predicting the points it was initially trained on may also be a result of the same information sparsity that enables overfitting in our baseline models. Specifically, if noise is present in regions of the data where the training dataset is sparse (as is the case at very negative potentials in the I_to,f_ SSI protocol in Figure 3C, where noisy measurements are spaced up to 20 mV apart in the training set), models may fit the noise itself rather than the underlying trend^14,41^. In this scenario, models that capture the underlying trend may fit such noise less precisely and have higher training error, but ultimately perform better on unseen data and achieve a lower validation error. Therefore, this simultaneously increased training error and decreased validation error seen in models optimized on the interpolated I_to,f_ dataset is consistent with interpolated models overfitting less to noise in sparsely sampled regions than their baseline counterparts.

### Validation of Simulated Conductance Traces

Because validation RMSE in the interpolated groups is partially affected by data leakage and our midpoint simulations cannot be scored against experimental data, we next compared simulated conductance time courses against measured traces whose overall shape was not directly constrained by the training data of either group (Figure 4). In the I_Na_ dataset (Figure 4, left), models from both groups closely followed the decay phase of measured conductance at all three test potentials. However, several baseline models failed to fully inactivate at 0 and +20 mV and instead settled into persistent conductance levels as high as about 50% of peak, well above the near-zero late conductance seen experimentally. Models trained on the interpolated I_Na_ dataset mostly lacked this behavior, with only two of the top 20 retaining a persistent conductance of about 15–20% of peak at +20 mV. Similarly, baseline I_to,f_ models (Figure 4, right) diverged widely from measured inactivation at +40 and +60 mV, with conductance at 10 ms spanning about 20% to 80% of peak across models and potentials, against measured values of about 55–60%. Models trained on the interpolated I_to,f_ dataset, however, clustered much more tightly around the measured trace at +40 mV and somewhat more tightly at +60 mV. Because our training protocols only constrain a single point in the time course of inactivation across both datasets, neither persistent I_Na_ conductance nor the extent of I_to,f_ inactivation at 10 ms was directly fit by either group. These unfit portions of each trace are thus analogous to the intervals between datapoints in our summary curves, and the deviations of baseline models within them mirror those seen between datapoints in Figures 2 and 3, suggesting that interpolation suppresses the same erratic overfitting behavior at the conductance trace level.

**Figure 4:**
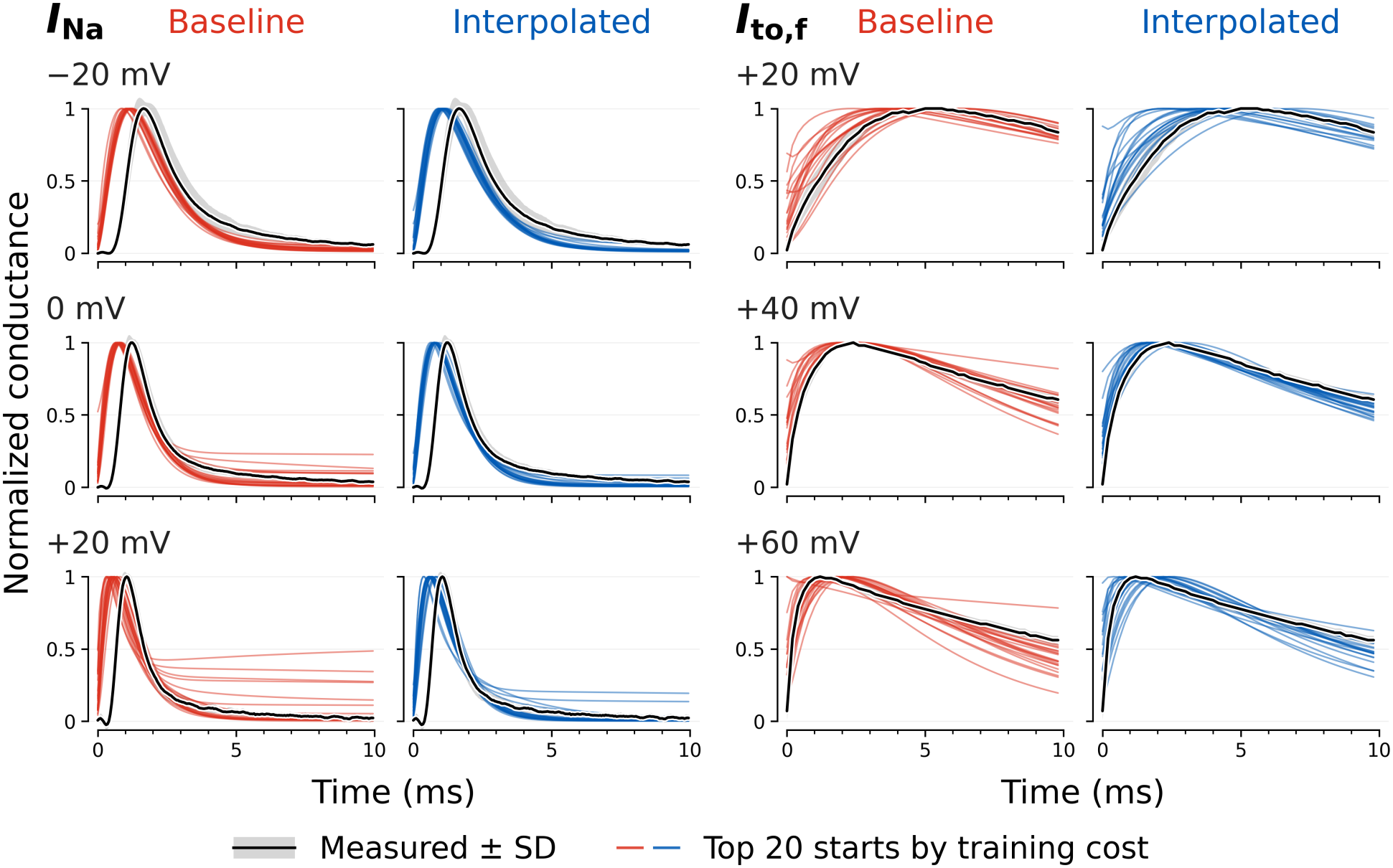
Validation of simulated conductance traces for the I_Na_ dataset (left) and the I_to,f_ dataset (right). Simulated conductance during depolarizing steps to the indicated potentials from the top 20 models by training error is shown for the baseline (red) and interpolated (blue) groups, and experimental traces are shown in black with a grey region showing the SD across all recorded cells. All traces are normalized to their own peak and shown over the first 10 ms of each step. Several baseline I_Na_ models fail to fully inactivate at 0 and +20 mV, and baseline I_to,f_ models diverge from the measured decay at +40 and +60 mV. Models trained on the interpolated datasets largely lack these deviations and group more tightly around the measured traces, consistent with suppressed overfitting in portions of each trace that neither group was directly fit to.

In contrast to these improvements, neither group precisely reproduced the time course of activation, with simulated conductance in both groups rising faster than in our experimental traces. Most notably, simulated I_Na_ conductance lacked the brief sigmoidal delay present in measured traces, which in native channels reflects sequential transitions through multiple closed states before opening^42^, suggesting that identified models reach the open state through fewer effective closed-state transitions. Because our training protocols in both the I_Na_ and I_to,f_ datasets constrain activation only through a single time-to-peak target, and these deviations appear to a similar degree in both groups, they likely reflect a shared limitation of the training data rather than any effect of interpolation. Despite this lack of effect in unconstrained regions, the closer and more consistent agreement of interpolated models overall suggests that their lower validation RMSE does not arise from data leakage alone.

### Increased Optimization Runtime

Each evaluation of a candidate parameter set requires re-simulating every datapoint in the training dataset. Because interpolation and supplementation increases that datapoint count, we also expected optimization runtime to increase. To measure this additional computational effort, we extracted runtimes from all optimization runs across both datasets. As shown in Figure 5A, optimization to the interpolation-supplemented versions of both experimental datasets took substantially more time than optimization on their baseline counterparts. Specifically, runtime for the I_Na_ dataset increased from an average of 14.8 minutes (SD 2.0) to 22.8 minutes (SD 3.3), while runtime for the I_to,f_ dataset increased from an average of 12.6 minutes (SD 1.0) to 20.8 minutes (SD 3.6). Some variation in runtime between runs in each group was expected, as nodes on our compute cluster did not always have matching hardware configurations and run-to-node assignment was not predetermined.

**Figure 5:**
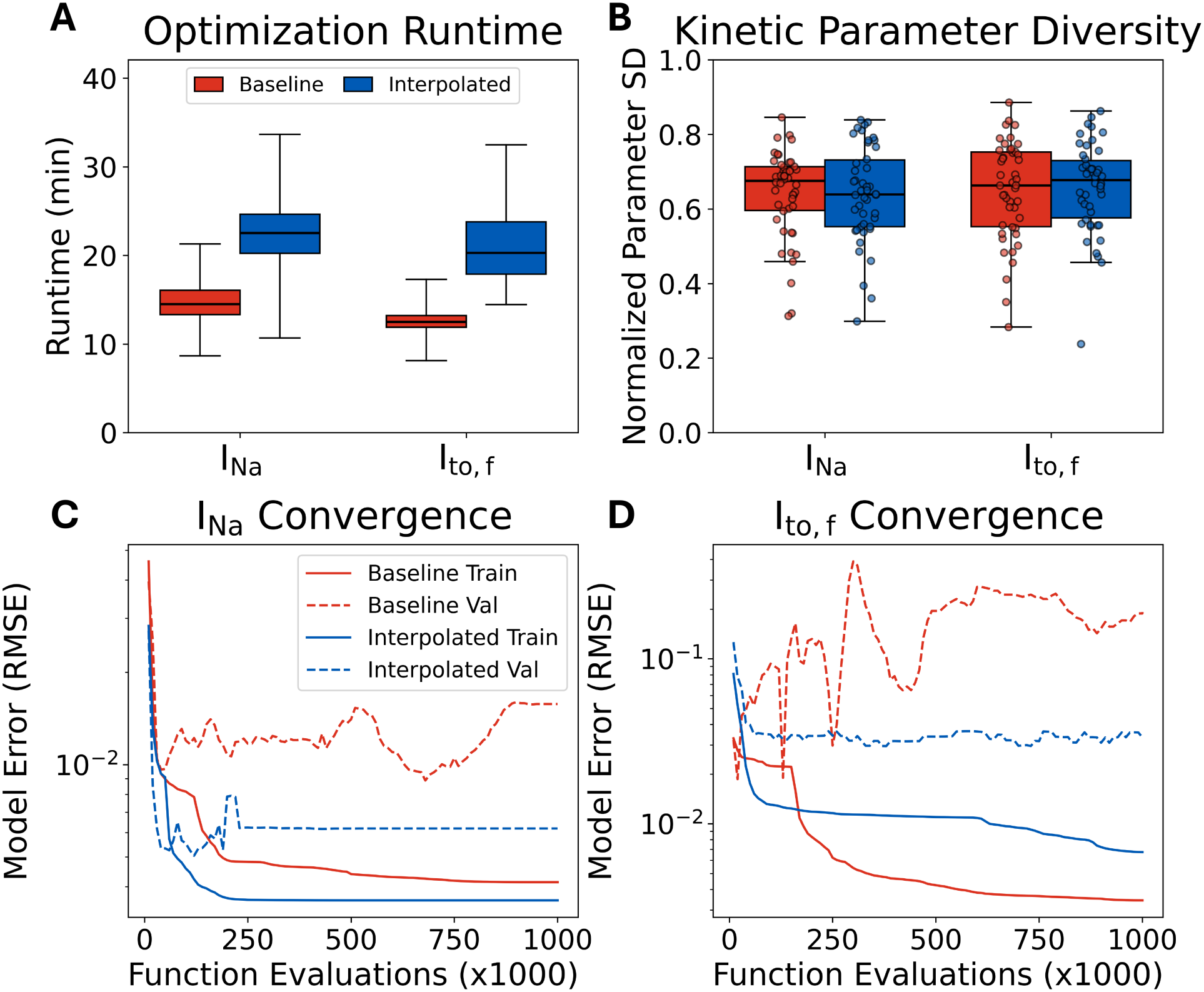
Comparison of optimization behavior. A. Box plots of optimization runtime per run for all groups, where boxes show the interquartile range and whiskers extend to the minimum and maximum. As expected, interpolating and supplementing the training dataset with additional datapoints increases average optimization runtime substantially for both experimental datasets. B. Box plots of the standard deviation of all kinetic parameters for the best 20 identified models in each group, normalized to the maximum deviation possible given the initial parameter bounds. A larger deviation indicates greater variation in a parameter’s value across parameter sets and lower parameter identifiability. Despite reducing overfitting, using the interpolation-supplemented dataset had little to no effect on parameter identifiability. C, D. Convergence plots of the lowest-training-error runs from both groups and experimental datasets. For either dataset, overfitting behavior is visible in the baseline group when additional function evaluations cause decreases in training error but increases in validation error. In contrast, validation error in the interpolated group remains relatively stable as training error decreases.

### Retention of Parameter Set Diversity

Theoretically, increasing the number of training datapoints further constrains the parameter search space by providing additional information in the form of additional error that influences what path an optimization algorithm takes to find a suitable parameter set^43^. However, as interpolating the training dataset does not truly collect more information about underlying ion channel behavior, supplementing with interpolated points to constrain the search space creates a theoretical risk of suppressing overfitting by simply incorrectly constraining the model to a single parameter set. While this may be desirable when it can be reasonably assumed that a single best parameter set exists, prior literature has shown that there are several equally optimal sets when optimizing Markov models to experimental summary curves^30^. From a physiological perspective, the identification of many equally accurate parameter sets has been shown to indicate a model’s predictive uncertainty^44^. Thus, ensuring an ensemble of distinct sets can be identified for later uncertainty evaluation is pivotal to the real-world applicability of our method.

To confirm that identified parameter sets remain diverse, we computed the standard deviation of each of the 46 optimized kinetic parameters across the top 20 parameter sets in each group and normalized it to its maximum possible value. On this scale, parameters spread uniformly across their full bounded range would have a normalized standard deviation of 1/√3, or about 0.58. As shown in Figure 5B, the average normalized standard deviation remained similar between groups for both datasets (0.64 in both I_Na_ groups, and 0.65 baseline and 0.66 interpolated for I_to,f_), slightly above this uniform reference. This variance implies that interpolated datasets do not artificially constrain the optimization landscape, and that the reduced overfitting reported above does not arise simply from convergence to a restricted subset of parameter space.

### Reduced Classical Overfitting Behavior

To provide additional insight into the differences in optimization behavior driven by the supplementation of our experimental datasets, we examined convergence plots from the pair of optimization runs with the lowest training errors from both datasets. As shown in Figures 5C and 5D, optimizing models to the baseline versions of both experimental datasets shows classical overfitting behavior: past a certain point, additional iterations improve training error at the expense of validation error. However, when models were optimized to the interpolated versions of both datasets, validation error remained relatively stable as training error decreased, indicating a successful attenuation of overfitting behavior.

## Discussion

In this study, we present a method for suppressing overfitting in ion channel kinetic models by generating supplemental training data with established numerical interpolation techniques. When the same large topology is optimized on both original and supplemented versions of an experimental dataset, parameter sets identified from the supplemented dataset overfit less, simulating withheld datapoints with about 73% and 82% lower error than their baseline counterparts and largely eliminating the erratic deviations seen between training points in baseline models. We also observed this reduction in overfitting across two behaviorally distinct test cases, voltage-gated sodium (I_Na_) and transient outward potassium (I_to,f_) currents. Beyond our primary reduction in overfitting, we believe the success of our approach reveals several additional implications for the future use of Markov models in ion channel modeling, which we discuss below.

### Interpolation-Supplementation as Model Regularization

In Markov modeling of ion channel kinetics, the finding that enriching a training dataset with additional datapoints reduces overfitting is not surprising. Literature on experimental design for and calibration of ion channel models shows that adding new experimental measurements to a training dataset provides a model with more information about the underlying biological behavior and thus better constrains its behavior under conditions unseen during training^30,45,46^. While our dataset supplementation strategy is similar in form, its theoretical mechanism is not immediately obvious, as interpolating new training points from a predefined trend does not gather additional experimental information about an ion channel’s behavior. Given this information-neutral approach, our method’s success suggests that large models exhibit complexity-precipitated overfitting. Specifically, a sufficiently complex model can recapitulate such arbitrary behavior between training points that an optimizer computes no meaningful difference between the training errors of a parameter set that follows the underlying biological trend and one that deviates erratically from it^14,43^. Examples of this behavior are shown on the I_Na_ G-V curve in Figure 2C, where the complex topology enables a model that deviates sharply upwards at −25 mV, back downwards at −20 mV, and then continues upwards following the rest of the data’s trend. In these cases, because the model can readily simulate rapid deviations that correct by the next training point, an optimization algorithm has no way to quantitatively distinguish between these two parameter sets. Dataset supplementation reduces this ambiguity by adding an error term at each interpolated location where an overfit model could previously deviate without penalty, influencing an optimizer to prioritize model smoothness over complexity. Therefore, we can infer that our method suppresses overfitting by acting as a dataset-level regularization technique, similar to bespoke dataset supplementation methods developed for data-constrained fields like deep learning^47,48^.

### Consideration of Parameter Identifiability

Given that dataset supplementation only constrains the trajectory a model can follow between sampled datapoints and, per our results in Figure 5B, causes no detectable change in dispersion of values in identified parameter sets, it is also important to consider the consequences of deploying practically unidentifiable models. Specifically, suppressing overfitting and improving parameter identifiability are distinct goals, and our method addresses only the first. Interpolated points add constraint only along the voltage or time axis of each existing protocol and therefore cannot distinguish between parameter sets that reproduce those protocols equally well but assign different values to the underlying transition rates. Resolving this practical unidentifiability typically requires new experimental measurements under conditions that drive the channel through different sequences of state occupancy, such as varied pulse durations and holding potentials, or information-rich voltage waveforms designed to separate the contributions of individual transition rates^45,46^. It is certainly possible for a Markov model to encode sequential state-dependent behavior precisely enough to accurately simulate protocols outside of its original training dataset^49^, but the results from our study cannot determine whether our data supplementation strategy makes such behavior more likely. Therefore, our method should be primarily seen as a means of suppressing overfitting so that models more accurately capture and simulate ion channel kinetics within a measured protocol space.

### Reevaluating Large Markov Model Topologies

Finally, if dataset supplementation makes high-quality parameterization of larger topologies consistently attainable, the complexity levels conventionally adopted for Markov models of ion channel kinetics may deserve reevaluation. As mentioned in our topology selection strategy, Mangold et al.^13^ previously observed a point of diminishing returns in model complexity beyond which additional free parameters increased the proportion of optimization runs that terminated early due to measured overfitting. Since our method reduced overfitting across both test scenarios, training with interpolation-supplemented datasets may also shift this point of diminishing returns to a higher complexity level, although our two-topology test case notably cannot itself establish whether this holds.

If larger models do become more consistently trainable, further work should determine the cases in which such models are actually desirable. The simplest model capable of reproducing the underlying data is typically preferred^45^, but prior work has shown that identifying this optimal model topology is a difficult task^11,13,35^, and studies of previously uncharacterized kinetic schemes may find it more effective to first fit a larger model that can be analyzed and subsequently simplified into a more compact representation^50^. Ultimately, the value of additional complexity depends on the question a model is built to answer, and future work identifying where larger topologies provide a measurable benefit will likely be more productive than increasing complexity by default.

## Limitations

There are several limitations to our study that warrant investigation in future work. One of our primary constraints is that supplementation was fixed at a single ratio, interpolating exactly one new point per pair of original experimental datapoints. Although this ratio removed nearly all visual evidence of overfitting, minor deviations remained in the I_Na_ time to 50% inactivation protocol and I_to,f_ time to 10% inactivation protocol in Figures 2I and 3I. While these deviations fell within the dataset’s average standard deviation, their persistence in the two most sparsely sampled protocols of either dataset suggests that a higher ratio of two or more points per pair may reduce overfitting further. In contrast, the G-V, SSI, and recovery protocols showed no visible overfitting to the interpolated version of either dataset, suggesting that supplementing these protocols in only a subset of their intervals may still sufficiently address overfitting while offsetting some of our method’s added runtime. Tuning this ratio on a per-protocol basis, rather than applying a uniform increase in dataset density, is therefore a natural extension of our method.

Additionally, our analysis was limited to current-level measurements of training fit and overfitting within the voltage-clamp protocols that are already present in the training dataset. While the modeled currents under these protocols shown in Figures 2F and 3F appear physiologically reasonable, membrane voltage in cell-scale action potential models rarely exhibits this square-step shape, acting instead as an entirely new protocol the model must generalize to. In a direct example of this risk, Mangold et al.^13^ found that 23 of 156 low-error I_to,f_ models and 89 of 169 low-error I_Na_ models fit to HEK-293 data contained inaccuracies that disruptively interact with other currents and lead to unphysiological changes at the whole-cell level. Therefore, if ion channel models trained under our interpolation-supplementation method are to be integrated into action potential simulations, it would be valuable for future studies to examine whether our method affects the likelihood that a channel-level model successfully integrates with a whole-cell counterpart.

Overall, our new Markov model optimization pipeline offers an approach for effectively fitting complex topologies that are underconstrained by the sparsity of their training datasets, without requiring additional experimental work. Alongside our approach, determining an optimal method of tuning interpolation ratios, testing reliability in whole-cell simulations, and exploring the fitting characteristics of large Markov topologies more generally will be vital to further developing highly complex yet accurate models of ion channel kinetics.

### Generative AI Disclosure

Generative artificial intelligence (Claude Opus 5 and 5.5, Claude Fable 5.2, GPT 6 Astra) was used during preparation of this work to assist with figure refinement, secondary verification of analyses, and editing and proofreading of manuscript text. We reviewed and edited all AI-assisted content and take full responsibility for the published work.

## References

1. Gurkiewicz, M. & Korngreen, A. A Numerical Approach to Ion Channel Modelling Using Whole-Cell Voltage-Clamp Recordings and a Genetic Algorithm. PLOS Comput. Biol. 3, e169 (2007).

2. Giugliano, M., Bove, M. & Grattarola, M. Insulin release at the molecular level: Metabolic-electrophysiological modeling of the pancreatic beta-cells. IEEE Trans. Biomed. Eng. 47, 611–623 (2000).

3. Rudy, Y. & Silva, J. R. Computational biology in the study of cardiac ion channels and cell electrophysiology. Q. Rev. Biophys. 39, 57–116 (2006).

4. Moreno, J. D. & Silva, J. R. Emerging methods to model cardiac ion channel and myocyte electrophysiology. Biophys. Rev. 4, 011315 (2023).

5. Tomek, J. et al. T-World Virtual Human Cardiomyocyte. I. Development, Validation, and Cell Arrhythmogenesis. Circ. Res. 138, e328073 (2026).

6. Hou, P., et al. The fully activated open state of KCNQ1 controls the cardiac “fight-or-flight” response. PNAS Nexus 3, pgae452 (2024).

7. Clancy, C. E. & Rudy, Y. Linking a genetic defect to its cellular phenotype in a cardiac arrhythmia. Nature 400, 566–569 (1999).

8. Silva, J. R. & Goldstein, S. A. N. Voltage-sensor movements describe slow inactivation of voltage-gated sodium channels I: Wild-type skeletal muscle NaV1.4. J. Gen. Physiol. 141, 309–321 (2013).

9. Colatsky, T. et al. The Comprehensive in Vitro Proarrhythmia Assay (CiPA) initiative — Update on progress. J. Pharmacol. Toxicol. Methods 81, 15–20 (2016).

10. Li, Z. et al. Assessment of an In Silico Mechanistic Model for Proarrhythmia Risk Prediction Under the CiPA Initiative. Clin. Pharmacol. Ther. 105, 466–475 (2019).

11. Lei, C. L., Whittaker, D. G. & Mirams, G. R. The impact of uncertainty in hERG binding mechanism on in silico predictions of drug-induced proarrhythmic risk. Br. J. Pharmacol. 181, 987–1004 (2024).

12. Moreno, J. D. et al. A Computational Model to Predict the Effects of Class I Anti-Arrhythmic Drugs on Ventricular Rhythms. Sci. Transl. Med. 3, 98ra83 (2011).

13. Mangold, K. E. et al. Identification of structures for ion channel kinetic models. PLOS Comput. Biol. 17, e1008932 (2021).

14. Whittaker, D. G., Clerx, M., Lei, C. L., Christini, D. J. & Mirams, G. R. Calibration of ionic and cellular cardiac electrophysiology models. WIREs Syst. Biol. Med. 12, e1482 (2020).

15. Silva, J. & Rudy, Y. Subunit interaction determines IKs participation in cardiac repolarization and repolarization reserve. Circulation 112, 1384–1391 (2005).

16. McKay, B. D. & Piperno, A. Practical graph isomorphism, II. J. Symb. Comput. 60, 94–112 (2014).

17. Hagberg, A. A., Schult, D. A. & Swart, P. J. Exploring Network Structure, Dynamics, and Function using NetworkX. Proc. 7th Python Sci. Conf. 11–15 (2008) doi:10.25080/TCWV9851.

18. Colquhoun, D. & Hawkes, A. G. A Q-Matrix Cookbook. in Single-Channel Recording (eds Sakmann, B. & Neher, E.) 589–633 (Springer US, Boston, MA, 1995). doi:10.1007/978-1-4419-1229-9_20.

19. Schoening, M. E. & Silva, J. R. Creating Computational Models of Ion Channel Dynamics. in Potassium Channels: Methods and Protocols (ed. Furini, S.) 139–156 (Springer US, New York, NY, 2024). doi:10.1007/978-1-0716-3818-7_9.

20. Catterall, W. A., Goldin, A. L. & Waxman, S. G. International Union of Pharmacology. XLVII. Nomenclature and Structure-Function Relationships of Voltage-Gated Sodium Channels. Pharmacol. Rev. 57, 397–409 (2005).

21. Kléber, A. G. & Rudy, Y. Basic Mechanisms of Cardiac Impulse Propagation and Associated Arrhythmias. Physiol. Rev. 84, 431–488 (2004).

22. Abriel, H. Cardiac sodium channel Nav1.5 and interacting proteins: Physiology and pathophysiology. J. Mol. Cell. Cardiol. 48, 2–11 (2010).

23. Mangold, K. E. et al. Mechanisms and models of cardiac sodium channel inactivation. Channels 11, 517–533 (2017).

24. Wagner, E. et al. Investigating the role of the I-II linker in Nav1.5 channel function. J. Gen. Physiol. 157, e202413692 (2025).

25. Makielski, J. C., Sheets, M. F., Hanck, D. A., January, C. T. & Fozzard, H. A. Sodium current in voltage clamped internally perfused canine cardiac Purkinje cells. Biophys. J. 52, 1–11 (1987).

26. Nerbonne, J. M. & Kass, R. S. Molecular physiology of cardiac repolarization. Physiol. Rev. 85, 1205–1253 (2005).

27. Johnson, E. K. et al. Differential Expression and Remodeling of Transient Outward Potassium Currents in Human Left Ventricles. Circ. Arrhythm. Electrophysiol. 11, e005914 (2018).

28. Yan, G.-X. & Antzelevitch, C. Cellular Basis for the Brugada Syndrome and Other Mechanisms of Arrhythmogenesis Associated With ST-Segment Elevation. Circulation 100, 1660–1666 (1999).

29. Jerng, H. H., Pfaffinger, P. J. & Covarrubias, M. Molecular physiology and modulation of somatodendritic A-type potassium channels. Mol. Cell. Neurosci. 27, 343–369 (2004).

30. Clerx, M., Beattie, K. A., Gavaghan, D. J. & Mirams, G. R. Four Ways to Fit an Ion Channel Model. Biophys. J. 117, 2420–2437 (2019).

31. Epperson, J. F. On the Runge Example. Am. Math. Mon. 94, 329–341 (1987).

32. De Boor, C. A Practical Guide to Splines. (Springer, New York, 2001).

33. Virtanen, P. et al. SciPy 1.0: fundamental algorithms for scientific computing in Python. Nat. Methods 17, 261–272 (2020).

34. Teed, Z. R. & Silva, J. R. A computationally efficient algorithm for fitting ion channel parameters. MethodsX 3, 577–588 (2016).

35. Menon, V., Spruston, N. & Kath, W. L. A state-mutating genetic algorithm to design ion-channel models. Proc. Natl. Acad. Sci. 106, 16829–16834 (2009).

36. Hansen, N. & Ostermeier, A. Completely Derandomized Self-Adaptation in Evolution Strategies. Evol. Comput. 9, 159–195 (2001).

37. Joe, S. & Kuo, F. Y. Constructing Sobol Sequences with Better Two-Dimensional Projections. SIAM J. Sci. Comput. 30, 2635–2654 (2008).

38. Kerby, D. S. The Simple Difference Formula: An Approach to Teaching Nonparametric Correlation. Compr. Psychol. 3, 11.IT.3.1 (2014).

39. Lever, J., Krzywinski, M. & Altman, N. Model selection and overfitting. Nat. Methods 13, 703–704 (2016).

40. Kapoor, S. & Narayanan, A. Leakage and the reproducibility crisis in machine-learning-based science. Patterns 4, 100804 (2023).

41. Hastie, T., Tibshirani, R. & Friedman, J. The Elements of Statistical Learning. (Springer New York, New York, NY, 2009). doi:10.1007/978-0-387-84858-7.

42. Aldrich, R. W., Corey, D. P. & Stevens, C. F. A reinterpretation of mammalian sodium channel gating based on single channel recording. Nature 306, 436–441 (1983).

43. Raue, A. et al. Structural and practical identifiability analysis of partially observed dynamical models by exploiting the profile likelihood. Bioinformatics 25, 1923–1929 (2009).

44. Shuttleworth, J. G. et al. Empirical Quantification of Predictive Uncertainty Due to Model Discrepancy by Training with an Ensemble of Experimental Designs: An Application to Ion Channel Kinetics. Bull. Math. Biol. 86, 2 (2024).

45. Fink, M. & Noble, D. Markov models for ion channels: versatility versus identifiability and speed. Philos. Trans. R. Soc. Math. Phys. Eng. Sci. 367, 2161–2179 (2009).

46. Lei, C. L., Clerx, M., Gavaghan, D. J. & Mirams, G. R. Model-driven optimal experimental design for calibrating cardiac electrophysiology models. Comput. Methods Programs Biomed. 240, 107690 (2023).

47. Ronneberger, O., Fischer, P. & Brox, T. U-Net: Convolutional Networks for Biomedical Image Segmentation. in Medical Image Computing and Computer-Assisted Intervention – MICCAI 2015 (eds Navab, N., Hornegger, J., Wells, W. M. & Frangi, A. F.) 234–241 (Springer International Publishing, Cham, 2015). doi:10.1007/978-3-319-24574-4_28.

48. Chawla, N. V., Bowyer, K. W., Hall, L. O. & Kegelmeyer, W. P. SMOTE: Synthetic Minority Over-sampling Technique. J. Artif. Intell. Res. 16, 321–357 (2002).

49. Shuttleworth, J. G. et al. Evaluating the predictive accuracy of ion-channel models using data from multiple experimental designs. Philos. Trans. R. Soc. Math. Phys. Eng. Sci. 383, 20240211 (2025).

50. Whittaker, D. G. et al. Ion channel model reduction using manifold boundaries. J. R. Soc. Interface 19, 20220193 (2022).

